# TRIAD: consensus-guided geometric deep learning for PROTAC ternary complex prediction

**DOI:** 10.64898/2026.12.19.775516

**Authors:** Tong Pan, Yi Hao, Xudong Guo, Fuyi Li

**Affiliations:** South Australian immunoGENomics Cancer Institute (SAiGENCI), College of Heath, Adelaide University, Adelaide, SA 5005

## Abstract

**Motivation:** PROTAC-induced ternary complex formation is a critical step in targeted protein degradation, providing a structural basis for degradation efficiency and selectivity. Accurate prediction of ternary complex structures is essential for understanding PROTAC-mediated molecular interactions and guiding rational degrader design. However, existing prediction methods remain limited in generating native-like protein-protein arrangements and reliably identifying high-quality structures from sampled conformations.

**Results:** In this study, we present TRIAD, a geometric deep learning framework designed to predict PROTAC-induced ternary complex structures. By integrating ternary equivariant graph encoding and interface-aware structural refinement, TRIAD jointly models protein-ligand and protein-protein interactions to reconstruct ternary complex architectures. TRIAD outperforms existing predictors in generating high-quality candidate structures, while its training-free geometric consensus strategy improves the mean top-1 DockQ from 0.267 to 0.458 compared with confidence-based ranking. Moreover, TRIAD provides structural insights into PROTAC-mediated ternary complex formation by revealing the interplay between buried surface area, steric compatibility and linker-dependent conformational viability. We further demonstrate its applicability to cancer-relevant SMARCA2 degraders and its potential to characterise differences in degradation activity across a series of BTK-targeting PROTACs. Together, TRIAD offers a computational framework for accurate ternary complex prediction and ensemble-based structural characterisation, facilitating structure-guided PROTAC design and optimisation.

**Availability and implementation:** TRIAD is available at https://github.com/orgs/ABILiLab/TRIAD for academic purposes.

## 1 Introduction

Proteolysis plays a fundamental role in cellular regulation (Guo *et al*. 2026; Li *et al*. 2023; Tsai *et al*. 2024). Selective protein degradation by the ubiquitin-proteasome system (UPS) relies on E3 ubiquitin ligase recognition of substrates, followed by ubiquitin conjugation and proteasomal degradation (Tsai *et al*. 2024). Targeted protein degradation (TPD) exploits this cellular machinery to eliminate therapeutically relevant proteins that are often difficult to target using conventional inhibitors (Tsai *et al*. 2024). Proteolysis-targeting chimeras (PROTACs), a major class of targeted protein degraders, consist of two protein-binding moieties connected by a chemical linker: one recognises a protein of interest (POI), and the other recruits an E3 ubiquitin ligase. The simultaneous engagement of both proteins promotes ternary complex formation, enabling ubiquitination and subsequent degradation of the POI (Winter *et al*. 2015). This therapeutic modality offers opportunities for targeting disease-associated proteins, particularly in cancer.

Productive ternary complex formation depends on the conformation of the intervening PROTAC and the relative spatial arrangement of the recruited proteins (Nowak *et al*. 2018). Beyond the binary protein-ligand interactions, newly induced protein-protein contacts contribute to ternary complex stability and binding cooperativity (Gadd *et al*. 2017), providing a structural basis for degradation efficiency and selectivity. The length, chemical composition and attachment geometry of the PROTAC linker influence the relative orientation of the POI and E3 ligase (Shi *et al*. 2026; Wurz *et al*. 2023), which may subsequently affect the accessibility of substrate lysine residues to the ubiquitination machinery. Determining these ternary arrangements is therefore central to understanding the structural determinants of PROTAC-mediated degradation. However, PROTAC conformational flexibility and the diversity of induced protein-protein interfaces make experimental structure determination and computational modelling particularly challenging (Dixon *et al*. 2022).

Early computational approaches to PROTAC-induced ternary complex prediction relied primarily on protein-protein docking constrained by the geometry of the bifunctional ligand. Docking algorithms such as RosettaDock (Zaidman *et al*. 2020) and PIPER (Kozakov *et al*. 2006) generate candidate protein arrangements, which are then ranked and refined based on interaction energies, steric compatibility, and ligand conformational feasibility. Geometric deep learning has emerged as a powerful approach for biomolecular structure modelling (Liu *et al*. 2026; Pan *et al*. 2026). More recently, DeepTernary (Xue *et al*. 2025) introduced equivariant geometric learning for ternary complex prediction, while AlphaFold 3 (Abramson *et al*. 2024) extended biomolecular structure prediction to complexes involving proteins and small molecules. Despite these advances, accurate ternary complex prediction requires not only generating native-like structures but also reliably identifying them within diverse candidate ensembles (Rovers and Schapira 2024). In ligand-guided assembly, satisfying both protein-ligand binding geometries does not necessarily yield a native-like protein-protein interface, motivating explicit refinement of the relative protein placement (Weng *et al*. 2021). Moreover, confidence estimates for individual predictions may not reliably reflect their structural accuracy, highlighting the need for effective pose-selection strategies.

Beyond predicting individual ternary structures, characterising the structural variability of candidate ensembles may provide additional insights into PROTAC-mediated molecular interactions. Buried surface area (BSA) has been used to investigate the relationship between protein-protein interface formation and ternary complex binding affinity (Wurz *et al*. 2023). However, extensive surface burial in computationally predicted structures does not necessarily indicate favourable intermolecular interactions, as artificially large interfaces may arise from steric overlap (Xue *et al*. 2025). Assessing both interface geometry and steric compatibility in predicted conformations may provide a more informative description of ternary complex formation, particularly when investigating the structural consequences of linker modifications (Zorba *et al*. 2018).

In this study, we present TRIAD, a geometric deep learning framework for predicting PROTAC-induced ternary complex structures from unbound protein structures and known protein-ligand binding geometries. TRIAD integrates ternary equivariant graph encoding with ligand-guided structure assembly and interface-aware rigid-body refinement to model the relative spatial arrangement of the three molecular components. We introduce a training-free geometric consensus ranking strategy exploiting structural agreement among independently sampled poses to better select native-like ternary structures. Benchmarking against existing methods demonstrates improved candidate generation and top-ranked prediction accuracy, while comparative analyses highlight the importance of effective pose selection. We further investigate the relationship between predicted interface geometry, binding affinity, and linker-dependent ternary complex formation through ensemble-based structural analyses, and we evaluate TRIAD on additional ternary complexes involving the cancer-relevant target SMARCA2. Together, these analyses establish a computational framework that integrates geometric structure prediction, ensemble-based pose selection and structural characterisation to support structure-guided PROTAC design.

## 2 Materials and Methods

### 2.1 Dataset and molecular graph representation

We followed the known-pocket unbound prediction protocol (Rao *et al*. 2023; Xue *et al*. 2025), using the unbound structures of the E3 ubiquitin ligase and protein of interest (POI), their respective ligand-binding geometries and PROTAC SMILES as inputs. Training complexes were obtained from the curated PDB dataset released with DeepTernary (Xue *et al*. 2025). We evaluated model performance on 22 experimentally determined PROTAC-induced ternary complexes.

Each complex was represented as three attributed geometric graphs, with heavy atoms and amino acid residues serving as nodes in the PROTAC and protein graphs, respectively (Guo *et al*. 2026). Initial PROTAC conformations were generated using RDKit (Riniker and Landrum 2015) and optimised using MMFF (Halgren 1996), with reference binding geometries incorporated during ligand initialisation. Graph construction, molecular feature encoding and pocket conditioning are described in Supplementary Methods S1.

### 2.2 Ternary equivariant encoder

We employed a ternary extension of the independent E(3)-equivariant graph matching network (IEGMN) (Ganea *et al*. 2021), comprising eight geometric message-passing layers with a hidden dimensionality of 256. Intra-graph message passing captures local molecular geometry (Ran *et al*. 2025), whereas cross-graph attention facilitates information exchange among the three components without requiring their initial spatial alignment (Pan *et al*. 2026). Node coordinates and features are iteratively updated, with ligand-specific geometry regularisation constraining deviations in local interatomic distances. The two protein branches share residue embedding, intra-graph message passing and coordinate and feature update parameters, while retaining independent cross-graph attention projections. The mathematical formulation is provided in Supplementary Methods S2.

### 2.3 Ligand-guided ternary complex assembly

The predicted PROTAC conformation serves as a scaffold for ternary complex assembly through two successive Kabsch alignments (Kabsch 1976). The PROTAC is first aligned to the E3-associated reference binding geometry. The unbound POI is subsequently positioned by aligning its reference binding-moiety coordinates to the corresponding atoms of the transformed PROTAC, preserving the internal geometry of both proteins. The alignment steps and decoder are detailed in Supplementary Methods S3.

### 2.4 Interface-aware POI pose refinement

As ligand-guided assembly does not explicitly optimise the induced protein-protein interface (Weng *et al*. 2021), TRIAD refines the rigid-body placement of the POI through iterative corrections of its reference binding points.

#### Interface-conditioned displacement prediction

Let 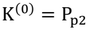 denote the initial POI reference point set. Given the current rigid-body transformation (R,t), each reference point is transformed into the E3 coordinate frame:

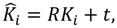

Local residue environments provide important information about protein structural organisation. For each transformed point, its k nearest E3 residues are identified according to Euclidean distance, with k = 16. The displacement of each reference point is computed as:

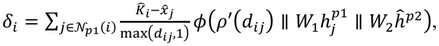

where 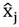 and 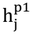 denote the coordinates and encoder-derived representation of E3 residue j, respectively, 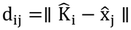 and 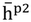 is the mean-pooled POI representation. The learnable projections W_1_ and W_2_ reduce the protein embedding dimensionality from 256 to 32. The distance encoding ρ′ comprises six Gaussian radial basis functions with scales of 1, 2, 4, 8, 16 and 32 Å.

The scalar displacement predictor is implemented as a multilayer perceptron. Further implementation details are provided in Supplementary Methods S3.

#### Iterative rigid-body refinement

To limit structural perturbations, the predicted displacement is smoothly bounded as:

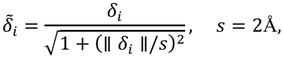

The bounded displacement is transformed into the local POI coordinate frame and applied to the reference pocket point:

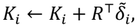

where g is a scalar gate controlling the magnitude of the correction. The rigid-body transformation is subsequently re-estimated as

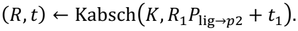

Here, R_1_ and t_1_ denote the ligand-to-E3 alignment, and P_lig→p2_ denotes the predicted POI-binding moiety coordinates before that alignment. Neighbouring E3 residues are recomputed after each update, and refinement is repeated for two iterations. The E3 ligase and PROTAC remain fixed while the POI is repositioned as a rigid body.

### 2.5 Inference and consensus-based pose selection

For each PROTAC, 40 candidate structures are generated using independent random seeds to sample initial ligand conformations and molecular placements. Ligand coordinates undergo geometry-constrained post-processing (Supplementary Methods S5). POI poses are compared in the common E3 reference frame without additional superposition:

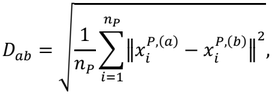

where 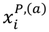 denotes the coordinates of POI residue *i* in candidate *a*. For an ensemble of *M* candidate structures, the consensus score of each candidate is defined as:

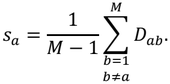

The prediction is selected as the geometric medoid of the ensemble:

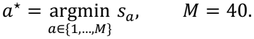

This strategy ranks candidate structures according to their mutual geometric agreement without requiring a learned scoring function or access to experimental ternary structures.

## 3 Results

### 3.1 TRIAD integrates interface-aware geometric modelling with ensemble-based pose selection

TRIAD is a geometric deep learning framework for predicting PROTAC-induced ternary complex structures by modelling the interplay between protein-ligand and protein-protein interactions. As illustrated in Fig. 1, TRIAD integrates four major components: a ternary equivariant graph encoder, a ligand-guided structure assembly module, an interface-aware rigid-body refinement module and a training-free consensus-based pose selection strategy.

**Fig. 1.**
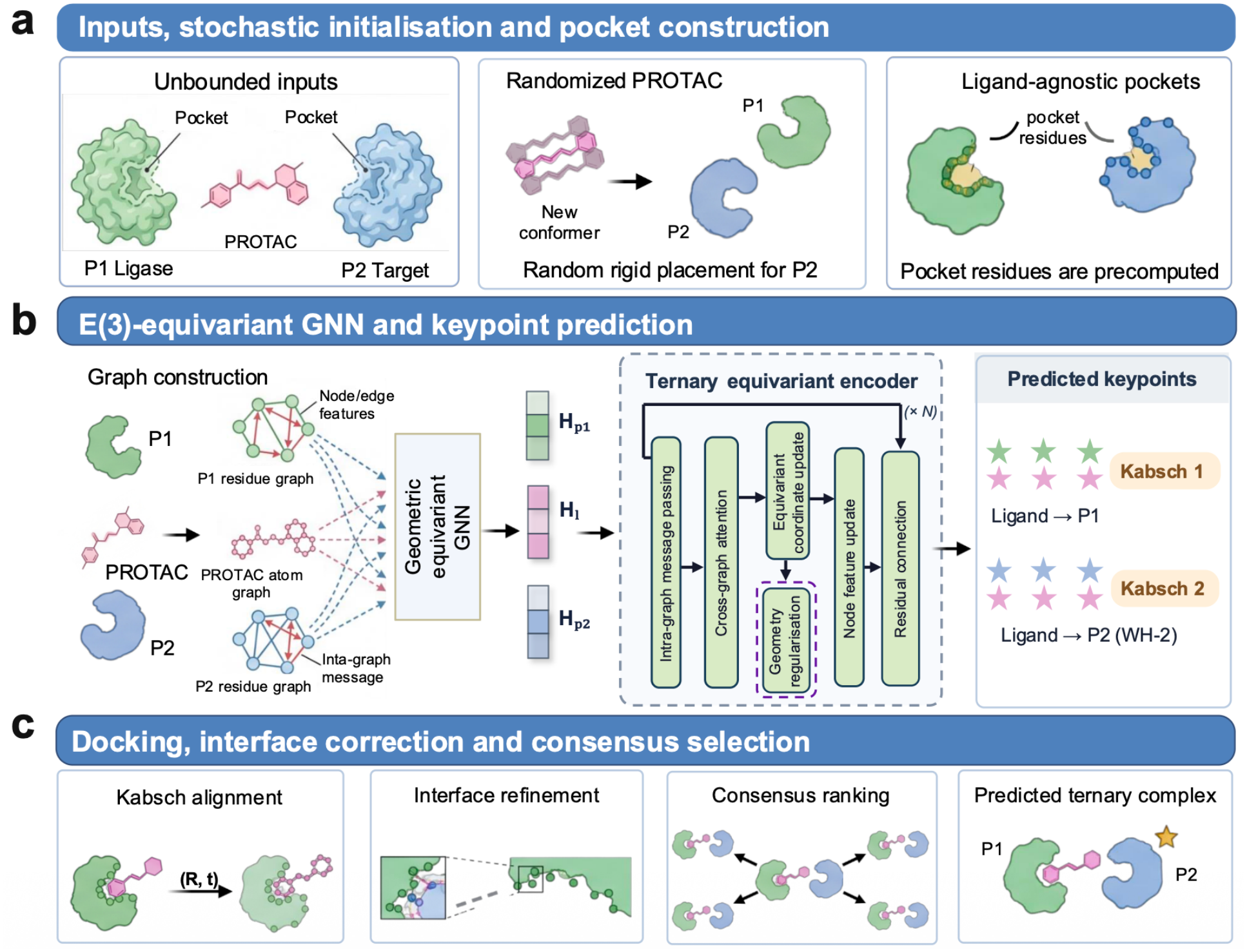
Overview of the TRIAD architecture for PROTAC-induced ternary complex structure prediction. (**a**) Input preparation. Given the unbound structures of the E3 ligase (P1) and protein of interest (P2), together with a PROTAC molecule and its known binding geometries, an initial PROTAC conformer is generated. (**b**) Ternary equivariant encoding. P1 and P2 are represented as residue-level graphs and the PROTAC as an atom-level graph. The three molecular graphs are processed through equivariant encoder layers, each integrating intra-graph message passing, cross-graph attention, coordinate updates and node feature updates. Ligand-specific geometry regularisation preserves local covalent geometry during coordinate updates. The predicted PROTAC coordinates and reference binding points are subsequently used for ligand-guided rigid-body alignment. (**c**) Ternary complex assembly, refinement and pose selection. Candidate ternary structures are reconstructed through successive Kabsch alignments, followed by interface-aware rigid-body refinement of P2 while keeping P1 and the PROTAC fixed. The final prediction is selected using a consensus ranking strategy.

TRIAD takes as input the unbound structures of the E3 ubiquitin ligase and protein of interest (POI), their respective ligand-binding geometries and the SMILES representation of the PROTAC. Following initial PROTAC conformer generation using RDKit, the three molecular components are represented as geometric graphs and jointly processed through eight equivariant encoder layers. Intra-graph message passing captures local structural environments, whereas cross-graph attention facilitates information exchange among the three molecular components. Ligand-specific geometry regularisation constrains deviations in local interatomic distances during coordinate updates.

The predicted PROTAC conformation subsequently serves as a structural scaffold for ternary complex assembly through two successive Kabsch alignments. As ligand-guided assembly does not explicitly optimise the induced protein-protein interface, TRIAD incorporates an interface-aware refinement module that predicts geometric corrections to the POI reference binding points using neighbouring E3 residues and encoder-derived protein representations. These corrections iteratively refine the rigid-body placement of the POI while keeping the E3 ligase and PROTAC fixed.

To identify representative structures from the sampled ensemble, TRIAD generates 40 candidate ternary complexes for each PROTAC and ranks them using a training-free geometric consensus strategy. Specifically, TRIAD calculates pairwise RMSDs between predicted POI poses in the E3 ligase reference frame and selects the candidate with the lowest mean RMSD to all other predictions as the geometric medoid. This strategy exploits structural agreement across independently sampled conformations without requiring additional model training or knowledge of the native ternary structure during inference.

### 3.2 TRIAD improves the accuracy of PROTAC-induced ternary complex structure prediction

We first evaluated TRIAD’s predictive performance on a benchmark dataset compiled by Rao *et al*. (2023), comprising 22 experimentally determined PROTAC-induced ternary complexes. Following the unbound evaluation protocol adopted by DeepTernary (Xue *et al*. 2025), we compared TRIAD with nine existing methods, including PRosettaC (Zaidman *et al*. 2020), Method 4 (Drummond and Williams 2019), Method 4B (Drummond *et al*. 2020), RosettaDock and FRODOCK-based methods (Weng *et al*. 2021), BOTCP (Rao *et al*. 2023), AlphaFold 3 (Abramson *et al*. 2024), Chai-1 (team *et al*. 2024), and DeepTernary (Xue *et al*. 2025). We assessed prediction performance using four metrics: best-of-N DockQ (Basu and Wallner 2016), the rank of the first acceptable prediction (DockQ ≥ 0.23), the proportion of predictions meeting the acceptable or higher CAPRI quality criteria (Méndez *et al*. 2003), and RMSD <10 Å.

As shown in Fig. 2a, TRIAD achieved the highest mean best-of-N DockQ (0.68), a 7.9% relative improvement over DeepTernary (0.63), followed by the RosettaDock-based method (0.56) and BOTCP (0.48). These results indicate that TRIAD generates higher-quality candidate ternary structures. TRIAD also achieved the lowest mean rank of the first acceptable prediction and performed comparably to DeepTernary in CAPRI quality classification and the proportion of predictions with RMSD < 10 Å, with both methods outperforming the other approaches in their respective comparisons.

**Fig. 2.**
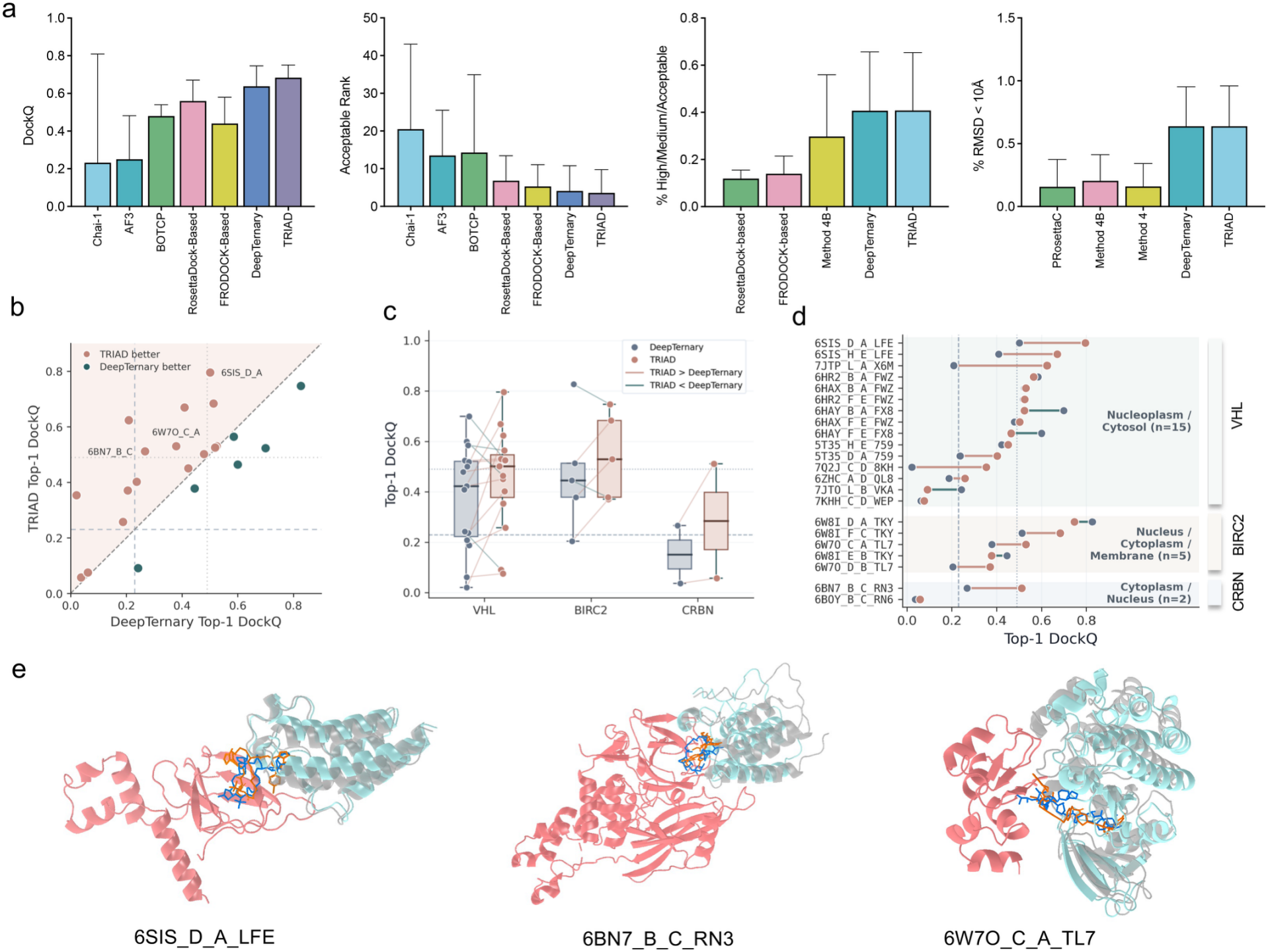
Performance evaluation of TRIAD on PROTAC-induced ternary complex structure prediction. **(a)** Comparison of TRIAD with existing methods on 22 PROTAC-induced ternary complexes in terms of mean best-of-N DockQ, mean rank of the first acceptable prediction, proportion of predictions meeting the CAPRI quality criteria and proportion of predictions with RMSD < 10 Å. **(b)** Complex-wise comparison of Top-1 DockQ scores between TRIAD and DeepTernary. **(c)** Distribution of Top-1 DockQ scores stratified by E3 ubiquitin ligase type: VHL (n = 15), BIRC2 (n = 5) and CRBN (n = 2). Connected points represent predictions for the same complex. **(d)** Comparison of individual Top-1 DockQ scores, grouped by E3 ligase subcellular localisation profiles. **(e)** Structural superimposition of TRIAD’s top-ranked predictions (cyan and blue for the protein and ligand, respectively) and experimentally determined structures (grey and orange for the protein and ligand, respectively) for three representative complexes.

Although best-of-N DockQ characterises the ability to generate native-like conformations, the accuracy of the top-ranked structure is more relevant to prospective applications, where the native structure is unavailable. We therefore compared the Top-1 DockQ scores of TRIAD and DeepTernary for individual ternary complexes (Fig. 2b). TRIAD outperformed DeepTernary on most benchmark complexes, with notable improvements for several complexes that were less accurately predicted by DeepTernary. Stratification by E3 ubiquitin ligase revealed higher median Top-1 DockQ scores for TRIAD across all three groups, including VHL (n = 15), BIRC2 (n = 5) and CRBN (n = 2) (Fig. 2c). Complex-level comparisons further showed that improvements were observed across E3 ligases with distinct subcellular localisation profiles, although TRIAD underperformed DeepTernary in several individual cases (Fig. 2d).

To illustrate the structural improvements underlying these performance gains, we selected three representative complexes for which TRIAD achieved higher Top-1 DockQ scores than DeepTernary, involving VHL, CRBN and BIRC2 (PDB IDs: 6SIS, 6BN7 and 6W7O, respectively; Fig. 2e) (Nowak *et al*. 2018; Schiemer *et al*. 2021; Testa *et al*. 2020). Structural superimposition revealed closer agreement between the relative protein orientations predicted by TRIAD and those observed in the experimental structures, with the corresponding DeepTernary predictions provided in the Supplementary Materials. Collectively, these results show that TRIAD improves both the generation of high-quality candidate conformations and the accuracy of top-ranked ternary structures on the PROTAC benchmark.

### 3.3 Effectiveness of model designs and pose-ranking strategies

We systematically investigated the effects of model architecture, conformational sampling, pose-ranking strategies and additional geometric constraints on ternary complex structure prediction. We first examined the influence of the hidden dimension and the number of attention heads on prediction accuracy (Fig. 3a and b). Increasing the hidden dimension from 64 to 256 improved the mean Top-1 DockQ from approximately 0.38 to 0.43, suggesting that a higher-dimensional representation provides a greater capacity for modelling ternary molecular interactions. In contrast, increasing the number of attention heads from one to eight progressively reduced the mean Top-1 DockQ from approximately 0.44 to 0.38. Based on these comparisons, we adopted a hidden dimension of 256 and a single attention head in TRIAD.

**Fig. 3.**
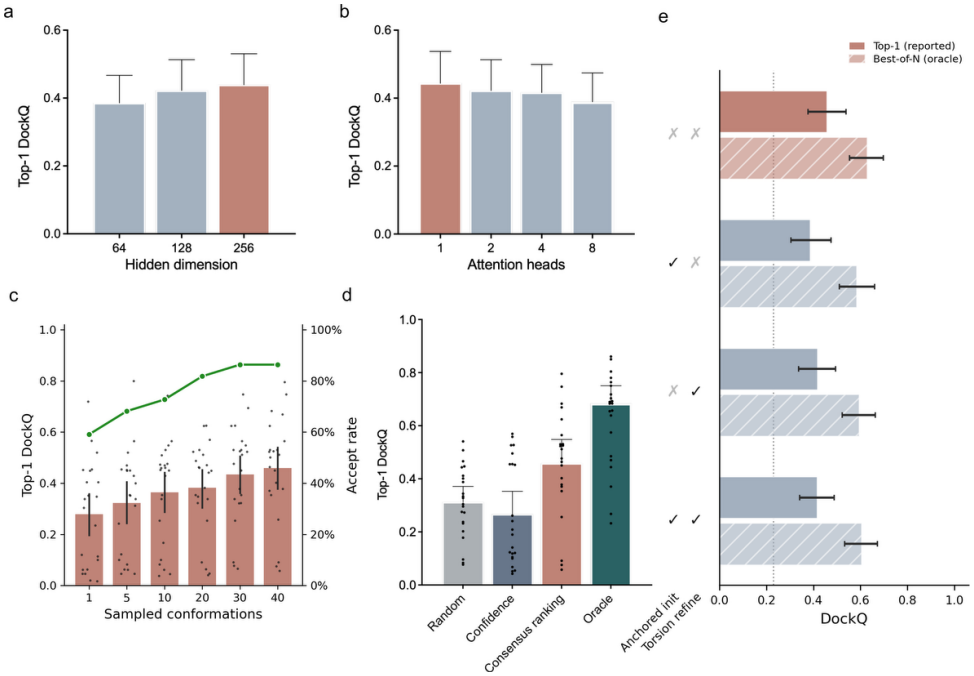
Evaluation of TRIAD configurations, conformational sampling and pose selection. (**a, b**) Effects of hidden dimension and attention heads on top-1 DockQ. (**c**) Effects of sampling size on best-of-N DockQ and acceptance rate (DockQ ≥ 0.23). (**d**) Comparison of pose selection strategies. (**e**) Ablation of anchor-constrained initialisation and torsion refinement. Solid and hatched bars indicate mean top-1 and best-of-N DockQ, respectively.

Given the conformational flexibility of PROTACs, we next investigated whether increasing the number of sampled conformations improved the likelihood of generating native-like ternary structures (Fig. 3c). Increasing the number of sampled conformations from one to 10 substantially improved the mean best-of-N DockQ from approximately 0.28 to 0.53. Further increasing the sample size to 30 yielded a mean DockQ of approximately 0.62, with all 22 benchmark complexes having at least one acceptable prediction (DockQ ≥ 0.23). Only marginal improvements were observed when the sample size was increased from 30 to 40, indicating diminishing returns from additional conformational sampling. These results highlight the importance of conformational diversity in generating high-quality candidate ternary structures.

Although increased conformational sampling facilitates the generation of native-like structures, identifying such structures without knowledge of the native complex remains challenging. We therefore compared our geometric consensus ranking strategy with random selection and learned confidence-based ranking (Fig. 3d). Consensus ranking achieved a mean Top-1 DockQ of approximately 0.45, substantially outperforming both random selection (0.31) and confidence-based ranking (0.26). Notably, confidence-based ranking performed worse than random selection on this benchmark, suggesting that the learned confidence scores were not reliable indicators of structural accuracy. Oracle selection achieved a mean DockQ of approximately 0.67, highlighting remaining potential to improve pose selection within the existing structural ensembles. These results show that geometric agreement among independently sampled structures provides an informative criterion for selecting native-like ternary conformations without requiring additional training.

Finally, we investigated whether additional ligand-level geometric constraints could further improve structural prediction by evaluating four configurations: the baseline (TRIAD), anchor-constrained conformer initialisation, bond-specific torsion refinement and their combination (Fig. 3e). The baseline achieved the highest mean Top-1 and best-of-N DockQ scores, with none of the additional geometric constraints improving either metric. Notably, substantial gaps between Top-1 and best-of-N DockQ persisted across all configurations (0.170-0.198), indicating that high-quality poses were frequently sampled but not optimally ranked. Together, these findings highlight pose selection as a key bottleneck in ternary complex prediction and motivate ensemble-based geometric consensus as an alternative to learned confidence-based ranking.

### 3.4 Geometrically viable pose ensembles provide insights into PROTAC-mediated ternary complex formation

Previous experimental studies have highlighted the importance of protein-protein interactions in PROTAC-mediated ternary complex formation and subsequent target degradation. Wurz *et al*. (2023) reported a negative correlation between the buried surface area (BSA) of VHL-PROTAC-SMARCA2 ternary complexes and their equilibrium dissociation constants (KLPT). To investigate whether TRIAD could recapitulate this experimentally observed relationship, we calculated the protein-protein BSA of the predicted VHL-PROTAC-SMARCA2 complexes. Consistent with the experimental observations, the predicted BSA was negatively correlated with ln(K_LPT_), with a correlation coefficient of −0.56 (Fig. 4a), suggesting that TRIAD captures structural features associated with ternary complex binding affinity.

**Fig. 4.**
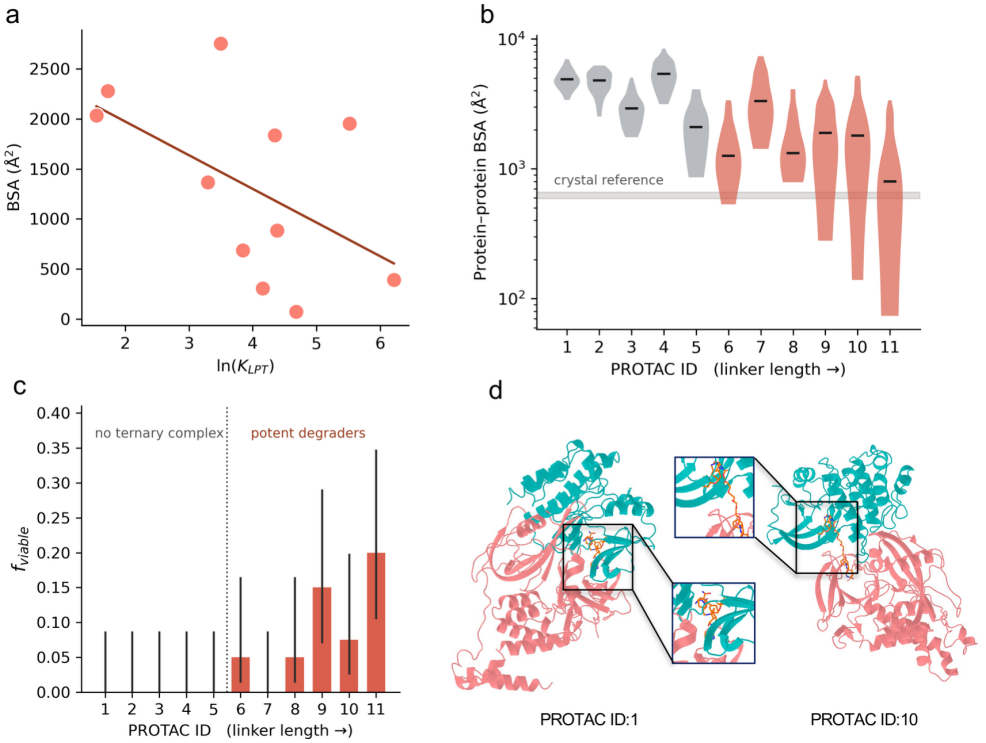
Structural characterisation of PROTAC-induced ternary complex formation. **(a)** Correlation between BSA and binding affinity ln(*K*_*LPT*_). The red line indicates linear regression. **(b)** Distribution of protein-protein BSA across predicted CRBN-BTK complexes with increasing linker length. The grey band indicates the crystallographic reference. **(c)** Fraction of structurally viable poses for each PROTAC, with potent degraders (6-11) highlighted in red. **(d)** Representative ternary structures induced by PROTACs 1 and 10, illustrating the effects of linker length on interprotein steric clashes and protein arrangement.

We next examined a series of 11 PROTACs previously characterised by Zorba *et al*. (2018) that recruit cereblon (CRBN) to induce degradation of Bruton’s tyrosine kinase (BTK). These PROTACs share similar protein-binding moieties but differ in linker lengths, providing an opportunity to investigate linker-dependent effects on ternary complex formation. Interestingly, PROTACs with shorter linkers generally exhibited larger protein-protein BSAs despite limited degradation activity (Fig. 4b). In contrast, several longer-linker PROTACs sampled conformations with BSA values approaching the crystallographic reference. These observations suggest that a larger predicted BSA does not necessarily indicate more favourable ternary complex formation, as excessive surface burial may arise from unrealistic interprotein overlap.

To address this limitation, we further characterised the predicted ensembles by calculating the fraction of conformations that satisfy geometric viability criteria based on BSA and steric compatibility (Fig. 4c). No geometrically viable conformations were identified among the sampled structures for PROTACs 1-5, whereas viable conformations were observed for most longer-linker PROTACs (6-11). PROTACs 9 and 11 achieved viable pose fractions of 0.15 and 0.20, respectively. This pattern broadly matched the reported differences in ternary complex formation and degradation activity across the PROTAC series.

Structural inspection further illustrated the geometric differences between ternary complexes induced by short- and long-linker PROTACs (Fig. 4d). The predicted structure induced by PROTAC 1 exhibited substantial interpenetration between CRBN and BTK, whereas PROTAC 10 accommodated a more geometrically plausible protein arrangement with reduced steric overlap. These structural comparisons provide a potential explanation for the unusually large BSA values observed for shorter-linker PROTACs.

Collectively, these results highlight the importance of interpreting BSA alongside steric compatibility when assessing predicted ternary complexes. Furthermore, the fraction of geometrically viable poses provides an ensemble-level structural descriptor that may complement individual structure-based metrics in characterising linker-dependent ternary complex formation and informing PROTAC prioritisation.

### 3.5 Evaluation of TRIAD on cancer-relevant SMARCA2 ternary complexes

Selective degradation of SMARCA2 has emerged as a promising therapeutic strategy for SMARCA4-deficient cancers, particularly non-small cell lung cancer, by exploiting the synthetic lethal relationship between these two chromatin remodelling ATPases. To assess TRIAD’s applicability to this therapeutically relevant system, we evaluated three additional experimentally determined VHL-PROTAC-SMARCA2 ternary complexes.

TRIAD achieved mean best-of-N and Top-1 DockQ scores of 0.89 and 0.65, compared with 0.63 and 0.57 for DeepTernary, respectively (Fig. 5a and b). The proportion of predictions with RMSD < 10 Å remained comparable between the two methods (Fig. 5d). Structural superimposition further revealed that TRIAD reproduced the overall protein orientations observed in the experimental structures (Fig. 5e). Although limited by the small sample size, these results illustrate the potential utility of TRIAD for structure-guided modelling of therapeutically relevant SMARCA2 degraders.

**Fig. 5.**
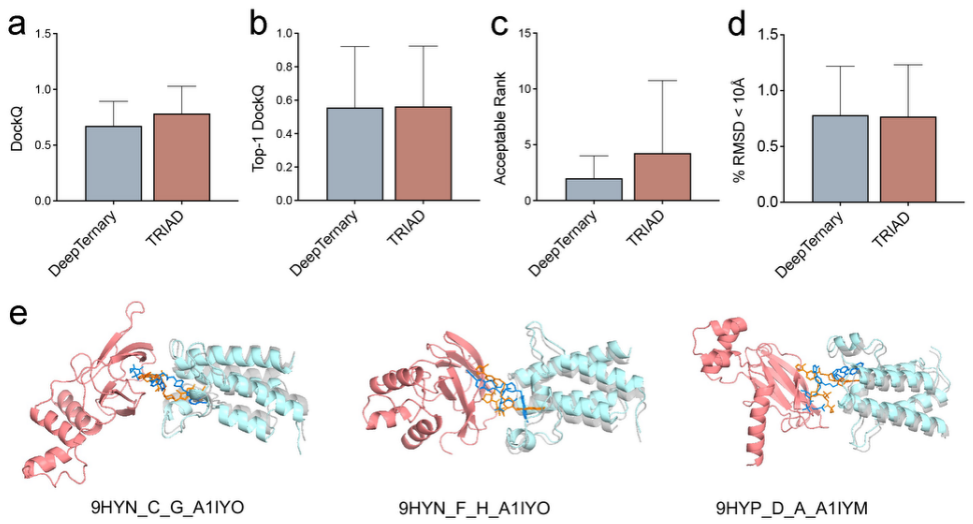
Evaluation of TRIAD on cancer-relevant SMARCA2 ternary complexes. **(a-d)** Comparison of best-of-N DockQ, Top-1 DockQ, rank of the first acceptable prediction and proportion of predictions with RMSD < 10 Å between TRIAD and DeepTernary, respectively. **(e)** Structural superimposition of predicted and experimental VHL-PROTAC-SMARCA2 ternary complexes.

## 4 Discussion and conclusion

Accurate characterisation of PROTAC-induced ternary complex structures is essential for understanding the molecular determinants of targeted protein degradation and guiding rational degrader design. However, PROTAC conformational flexibility and the diversity of induced protein-protein interfaces pose considerable challenges for computational structure prediction. In this study, we developed TRIAD, a geometric deep learning framework that integrates interface-aware structural modelling with ensemble-based pose selection. TRIAD outperformed existing methods in generating high-quality candidate structures, achieving a mean best-of-N DockQ of 0.68 on the PROTAC benchmark. It also improved the accuracy of top-ranked predictions across multiple E3 ligases. Evaluation on additional VHL-PROTAC-SMARCA2 ternary complexes further illustrated its potential for modelling degraders targeting therapeutically relevant proteins in cancer.

A key finding of this study is that generating native-like ternary structures and reliably identifying them are distinct challenges. Although sampling more conformations improved the quality of the candidate ensembles, substantial differences persisted between oracle and Top-1 prediction accuracy. Interestingly, introducing additional ligand-level geometric constraints did not consistently improve structural prediction, suggesting that more restrictive conformational modelling does not necessarily yield more accurate ternary arrangements. In contrast, geometric consensus ranking substantially improved Top-1 DockQ compared with learned confidence-based ranking without requiring additional model training. This result highlights the value of structural agreement among independently sampled predictions as an alternative criterion for pose selection.

Beyond structure prediction, TRIAD provides an opportunity to investigate the structural determinants of PROTAC-mediated ternary complex formation. Our analysis revealed a negative correlation between predicted protein-protein buried surface area (BSA) and ternary complex dissociation constants. However, larger BSA values did not necessarily correspond to more favourable ternary complex formation, particularly for short-linker PROTACs, where excessive surface burial could arise from unrealistic protein interpenetration. By jointly considering BSA and steric compatibility, the fraction of geometrically viable poses broadly recapitulated the experimentally observed differences in degradation activity across a series of BTK-targeting PROTACs. These findings highlight the limitations of assessing ternary complexes using individual structural descriptors and suggest that ensemble-level characterisation may provide complementary information for evaluating linker modifications and prioritising potential degraders.

Despite these encouraging results, several limitations remain. The limited availability of experimentally determined ternary complexes restricts comprehensive evaluation across diverse E3 ligases, protein targets and PROTAC chemotypes. TRIAD also requires prior protein-ligand binding geometries and treats proteins as rigid bodies during final assembly, limiting its applicability to systems involving substantial conformational rearrangements. Moreover, geometric consensus may favour incorrect structures when the sampled ensemble converges towards non-native binding modes. Future work incorporating flexible protein modelling, physics-informed scoring and additional experimental data may improve prediction accuracy and robustness. As productive degradation also depends on ubiquitination efficiency, binding kinetics and cellular context, geometrically viable pose fractions should not be interpreted as direct measures of degradation activity, but may provide additional information for predicting PROTAC degradation activity (Liu *et al*. 2025). In conclusion, TRIAD provides a computational framework for integrating ternary complex structure prediction, ensemble-based pose selection and structural characterisation, with potential applications in structure-guided PROTAC optimisation and targeted protein degradation.

