## Supplementary Material for "TRIAD: consensus-guided geometric deep learning for PROTAC ternary complex prediction"

**Supplementary materials**

1. **Dataset preparation and molecular graph construction**

We followed the known-pocket unbound prediction protocol (Rao *et al.* 2023; Xue *et al.* 2025), in which the unbound structures of the E3 ubiquitin ligase and protein of interest (POI), together with their respective PROTAC-binding geometries, are provided as model inputs. Training complexes were obtained from the curated PDB dataset released with DeepTernary (Xue *et al.* 2025) and clustered according to protein sequence and ligand similarity. During each training epoch, one complex was sampled from each cluster, with probabilities of 0.8 and 0.2 for sampling from all cluster members and representative structures only, respectively. Model performance was evaluated on a benchmark comprising 22 experimentally determined PROTAC-mediated ternary complexes.

Each ternary complex is represented as three attributed geometric graphs, $G_{L}$, $G_{E}$ and $G_{P}$, corresponding to the PROTAC, E3 ligase and POI, respectively. Each graph is defined as

$$G_{i}=\left( V_{i},A_{i},X_{i},H_{i} \right), i\in\{L,E,P\},$$

where $V_{i}$ denotes the node set, $A_{i}$ encodes graph connectivity, $X_{i}\in\mathbb{R}^{n_{i}\times3}$ contains node coordinates, and $H_{i}\in\mathbb{R}^{n_{i}\times d_{i}}$ represents node features.

The PROTAC graph comprises heavy atoms, with edges connecting atom pairs separated by less than 5 Å. Initial ligand conformations are generated using the ETKDGv2 algorithm implemented in RDKit (Riniker and Landrum 2015), followed by MMFF optimisation (Halgren 1996). Atom representations are obtained by summing learnable embeddings of 16 categorical descriptors, including atomic identity, chirality, degree, formal charge, hybridisation and ring membership. Each protein is represented as a residue-level graph, with Cα coordinates defining the node positions and edges connecting up to 10 neighbouring residues within 30 Å. Amino acid identities are encoded using learnable embeddings. Node representations in all three graphs are augmented with five-dimensional descriptors of local geometric anisotropy.

Edge features comprise a 15-dimensional radial encoding of pairwise distances:

$$f_{ji}^{\mathrm{dist}}=\left[ \exp\left( -\frac{\left( d_{ji}/c \right)^{2}}{{1.5}^{s}} \right) \right]_{s=0}^{14},$$

where $d_{ji}$ denotes the distance between nodes $i$ and $j$, and $c$ is set to 0.75 and 4 for ligand and protein graphs, respectively. Protein edge features additionally incorporate a 12-dimensional orientation descriptor derived from residue-specific backbone coordinate frames.

Binding-pocket membership is determined using a 6 Å distance cutoff between ligand heavy atoms and protein Cα atoms and encoded through learnable pocket embeddings. To incorporate the known binding geometries into ligand initialisation, the coordinates of the E3-binding moiety are assigned from its reference binding geometry, whereas the reference geometry of the POI-binding moiety is rigidly superposed onto the corresponding atoms of the generated conformer. The remaining ligand atoms retain their initial coordinates.

2. **Ternary equivariant encoder architecture**

We employed a ternary extension of the independent E(3)-equivariant graph matching network (IEGMN) (Ganea *et al.* 2021) to encode the structural and interaction features of the three molecular components. The encoder comprises eight layers with a hidden dimensionality of 256, integrating intra-graph message passing, cross-graph attention and equivariant coordinate updates.

**Intra-graph message passing.** Let $h_{i}^{\left( l \right)}$ and $x_{i}^{\left( l \right)}$ denote the feature embedding and spatial coordinates of node $i$ at layer $l$. Messages between neighbouring nodes are computed as

$$m_{j\to i}^{\left( l \right)}=\phi^{e}\left( h_{i}^{\left( l \right)}\parallel h_{j}^{\left( l \right)}\parallel f_{ji}\parallel\rho\left( x_{i}^{\left( l \right)}-x_{j}^{\left( l \right)} \right) \right),$$

where $\phi^{e}$ is a learnable message function, $\parallel$ denotes concatenation, and $\rho$ is a multi-scale radial encoding defined as

$$\rho\left( v \right)=\left[ \exp\left( -\frac{\parallel v\parallel^{2}}{\kappa\sigma_{s}} \right) \right]_{s=0}^{14}, \sigma_{s}={1.5}^{s},$$

with $\kappa=1$ for the PROTAC graph and $\kappa=10$ for the protein graphs.

**Cross-graph attention.** Each node aggregates information from the nodes of the remaining two molecular graphs through feature-based attention. Let $\mathcal{K}_{i}$ denote the set of nodes belonging to the other two graphs. The attention weights are computed as

$$a_{j\to i}^{\left( l \right)}=\frac{\exp\left( q_{i}^{\left( l \right)\top}k_{j}^{\left( l \right)} \right)}{\sum_{u\in\mathcal{K}_{i}} \exp\left( q_{i}^{\left( l \right)\top}k_{u}^{\left( l \right)} \right)},$$

where $q_{i}^{\left( l \right)}$ and $k_{j}^{\left( l \right)}$ are obtained through learnable linear projections followed by LeakyReLU activation. The cross-graph representation is subsequently computed as

$$\mu_{i}^{\left( l \right)}=\sum_{j\in\mathcal{K}_{i}} a_{j\to i}^{\left( l \right)}W_{V}h_{j}^{\left( l \right)}.$$

This formulation enables intermolecular information exchange without explicitly imposing distance constraints between the initially unaligned molecular components.

**Coordinate and feature updates.** Node coordinates are updated through weighted aggregation of direction-normalised relative position vectors:

$$x_{i}^{\left( l+1 \right)}=\beta x_{i}^{\left( 0 \right)}+\left( 1-\beta\right)x_{i}^{\left( l \right)}+\frac{\gamma}{\left| \mathcal{N}_{i} \right|}\sum_{j\in\mathcal{N}_{i}} \frac{x_{i}^{\left( l \right)}-x_{j}^{\left( l \right)}}{\parallel x_{i}^{\left( l \right)}-x_{j}^{\left( l \right)}\parallel}\phi^{x}\left( m_{j\to i}^{\left( l \right)} \right),$$

where $\mathcal{N}_{i}$ denotes the intra-graph neighbourhood of node $i$, $\phi^{x}$ is a learnable scalar-valued function, $\beta=0.25$, and $\gamma$ is a learnable scaling parameter initialised to 0.01. Following each coordinate update, ligand coordinates undergo an additional geometry regularisation step that penalises deviations in one- and two-hop interatomic distances from those of the initial conformer.

Node features are subsequently updated as

$$h_{i}^{\left( l+1 \right)}=\left( 1-\alpha\right)h_{i}^{\left( l \right)}+\alpha\phi^{h}\left( h_{i}^{\left( l \right)}\parallel\frac{1}{\left| \mathcal{N}_{i} \right|}\sum_{j\in\mathcal{N}_{i}} m_{j\to i}^{\left( l \right)}\parallel\mu_{i}^{\left( l \right)}\parallel f_{i} \right),$$

where $f_{i}$ denotes the original node features, $\phi^{h}$ is a learnable feature update function, and $\alpha=0.5$. Residual connections are applied to layers with matching input and output dimensionalities.

The two protein branches share parameters for residue embedding, intra-graph message passing and coordinate and feature updates, while their cross-graph attention projections are independently parameterised.

Cross-graph attention contributes directly to the node feature update, whereas coordinate updates use intra-graph messages. The three graph branches are updated across the encoder layers.

3. **Ligand-guided assembly and interface-aware refinement**

**Ligand-guided assembly and decoder**

The ternary complex is assembled by rigidly aligning the encoder-predicted PROTAC conformation and the unbound POI structure to the reference E3 ligase. Let $P_{p1}$ and $P_{p2}$ denote the reference coordinates of the E3- and POI-binding moieties, respectively, expressed in their corresponding protein coordinate frames. Given the predicted ligand coordinates $X_{\mathrm{lig}}$, the corresponding ligand-side point sets are extracted as

$$P_{lig\to p1}=X_{\mathrm{lig}}\left[ m_{1} \right],$$

$$P_{lig\to p2}=X_{\mathrm{lig}}\left[ m_{2} \right],$$

where $m_{1}$ and $m_{2}$ denote the atom-level masks associated with the two binding interfaces.

Initial complex assembly is performed through two successive Kabsch alignments. First, the predicted ligand conformation is aligned to the E3-associated reference binding geometry:

$$\left( R_{1},t_{1} \right)=Kabsch\left( P_{lig\to p1},P_{p1} \right),$$

$$\hat{X}_{\mathrm{lig}}=R_{1}X_{\mathrm{lig}}+t_{1}.$$

The POI is subsequently positioned by aligning its reference binding-moiety coordinates to the corresponding atoms of the transformed PROTAC:

$$\left( R_{2}^{0},t_{2}^{0} \right)=Kabsch\left( P_{p2},R_{1}P_{lig\to p2}+t_{1} \right),$$

$$\hat{X}_{p2}^{0}=R_{2}^{0}X_{p2}^{\mathrm{unbound}}+t_{2}^{0}.$$

During backbone training, the observed binding-moiety geometries can replace the corresponding predicted ligand-side point sets, with rigid superposition applied to the second binding moiety. During inference, both ligand-side point sets are extracted directly from the predicted ligand coordinates.

The architecture additionally incorporates a two-way Transformer decoder (Vaswani *et al.* 2017) with learnable queries for keypoint prediction and POI confidence estimation. Under the known-pocket protocol, the decoder-predicted keypoints are replaced by the point sets defined above, while the decoder-derived confidence representation is retained for estimating POI RMSD.

**Implementation of interface-aware refinement**

The initial ternary arrangement is determined by the predicted PROTAC conformation and the two reference binding geometries, without explicitly optimising the induced protein-protein interface. We therefore introduce an interface-aware refinement module that adjusts the rigid-body placement of the POI through iterative corrections of its reference pocket points.

**Interface-conditioned displacement prediction.** Let $K^{\left( 0 \right)}=P_{p2}$ denote the initial POI reference point set. Given the current rigid-body transformation $\left( R,t \right)$, each reference point is transformed into the E3 coordinate frame:

$$\hat{K}_{i}=RK_{i}+t.$$

For each transformed point, its $k$ nearest E3 residues are identified according to Euclidean distance, with $k=16$. The displacement of each reference point is computed as

$$\delta_{i}=\sum_{j\in\mathcal{N}_{p1}\left( i \right)} \frac{\hat{K}_{i}-\hat{x}_{j}}{\max\left( d_{ij},1 \right)}\cdot\phi\left( \rho'\left( d_{ij} \right)\parallel W_{1}h_{j}^{p1}\parallel W_{2}\bar{h}^{p2} \right),$$

where $\hat{x}_{j}$ and $h_{j}^{p1}$ denote the coordinates and encoder-derived representation of E3 residue $j$, respectively, $d_{ij}=\parallel\hat{K}_{i}-\hat{x}_{j}\parallel$, and $\bar{h}^{p2}$ is the mean-pooled POI representation. The learnable projections $W_{1}$ and $W_{2}$ reduce the protein embedding dimensionality from 256 to 32. The distance encoding $\rho'$ comprises six Gaussian radial basis functions with scales of 1, 2, 4, 8, 16 and 32 Å.

The scalar function $\phi$ is parameterised by a three-layer multilayer perceptron with SiLU activations and a hidden dimensionality of 64. Its output layer is initialised to zero to preserve the initial ligand-guided placement. Spatial coordinates entering the displacement predictor are detached from the computational graph, while protein feature embeddings remain differentiable.

**Iterative rigid-body refinement.** To limit structural perturbations, the predicted displacement is smoothly bounded as

$$\tilde{\delta}_{i}=\frac{\delta_{i}}{\sqrt{1+\left( \parallel\delta_{i}\parallel/s \right)^{2}}}, s=2 \text{Å}.$$

The bounded displacement is transformed into the local POI coordinate frame and applied to the reference pocket point:

$$K_{i}\leftarrow K_{i}+gR^{\top}\tilde{\delta}_{i},$$

where $g$ is a scalar gate controlling the magnitude of the correction. The rigid-body transformation is subsequently re-estimated as

$$\left( R,t \right)\leftarrow Kabsch\left( K,R_{1}P_{lig\to p2}+t_{1} \right).$$

The neighbouring E3 residues are recomputed following each update, and the refinement procedure is repeated for two iterations. The final POI coordinates are obtained as

$$\hat{X}_{p2}^{\mathrm{final}}=R_{2}^{\mathrm{final}}X_{p2}^{\mathrm{unbound}}+t_{2}^{\mathrm{final}}.$$

Throughout refinement, the E3 ligase and PROTAC coordinates remain fixed, whereas the POI is repositioned as a rigid body, preserving its internal structural geometry.

**4. Model training and optimisation**

The model is trained in two stages, with the ternary equivariant encoder and keypoint decoder optimised in the first stage and the interface-aware refinement module trained against the frozen backbone in the second stage.

**Training data and augmentation.** Protein structures are extracted from experimentally determined ternary complexes, and ligand conformations are generated using RDKit. The input order of the two proteins is randomly permuted with a probability of 0.5. One protein is designated as the reference and held fixed, while the other protein and the ligand conformer are subjected to independent random rotations and translations, with a translation distance of 5 Å. Input coordinates are normalised, and isotropic Gaussian noise is introduced into node features and coordinates during backbone training.

**Training objective.** The model objective comprises ligand coordinate regression, ligand conformational alignment, steric intersection, optimal transport, POI coordinate regression and confidence estimation:

$$\begin{matrix} \mathcal{L}=\lambda_{\mathrm{lig}}\mathcal{L}_{\mathrm{lig}}+\lambda_{\mathrm{align}}\mathcal{L}_{\mathrm{align}}+\lambda_{\mathrm{int}}\mathcal{L}_{\mathrm{int}} \\ +\lambda_{\mathrm{OT}}\mathcal{L}_{\mathrm{OT}}+\lambda_{\mathrm{init}}\mathcal{L}_{\mathrm{POI}}^{\mathrm{init}} \\ +\lambda_{\mathrm{final}}\mathcal{L}_{\mathrm{POI}}^{\mathrm{final}}+\lambda_{\mathrm{conf}}\mathcal{L}_{\mathrm{conf}}, \end{matrix}$$

where $\mathcal{L}_{\mathrm{lig}}$ and $\mathcal{L}_{\mathrm{align}}$ denote the mean squared errors (MSEs) between predicted and experimental ligand coordinates before and after rigid-body superposition, respectively. The POI coordinate losses, $\mathcal{L}_{\mathrm{POI}}^{\mathrm{init}}$ and $\mathcal{L}_{\mathrm{POI}}^{\mathrm{final}}$, quantify the coordinate deviations of the initial and refined POI placements, respectively. The confidence loss $\mathcal{L}_{\mathrm{conf}}$ is defined as the L1 regression loss between the predicted confidence value and the realised coordinate error of the initial POI placement.

The steric intersection loss $\mathcal{L}_{\mathrm{int}}$ follows the body-intersection formulation introduced in EquiBind (Stärk *et al.* 2022). Specifically, the molecular surface of an atomic set $\mathcal{A}$ is approximated by a smooth function:

$$G\left( \mathcal{A},x \right)=-\sigma\log\left( \epsilon+\sum_{a\in\mathcal{A}} \exp\left( -\frac{\parallel x-a\parallel^{2}}{\sigma} \right) \right),$$

where $\sigma=8$, and steric intersections are penalised bidirectionally using a surface threshold of 1. The optimal transport loss $\mathcal{L}_{\mathrm{OT}}$ quantifies the minimum transport cost between predicted keypoints and reference pocket coordinates, using squared Euclidean distances as transport costs. Both losses are computed separately for the E3 ligase and POI and averaged.

**Two-stage optimisation.** During the first stage, the backbone is optimised using the ligand coordinate, conformational alignment, steric intersection, optimal transport and confidence losses:

$$\mathcal{L}^{\left( 1 \right)}=\mathcal{L}_{\mathrm{lig}}+\mathcal{L}_{\mathrm{align}}+\mathcal{L}_{\mathrm{int}}+\mathcal{L}_{\mathrm{OT}}+\mathcal{L}_{\mathrm{conf}}.$$

All five loss terms are assigned unit weights, while both POI coordinate loss weights are set to zero. The initial POI placement is therefore constrained indirectly through ligand conformation prediction and pocket keypoint matching.

For the proposed second-stage training, the pretrained backbone, including the encoder, keypoint decoder and confidence head, is frozen, and both POI coordinate loss weights are set to one. The effective objective for refinement optimisation is

$$\mathcal{L}_{\mathrm{eff}}^{\left( 2 \right)}=\mathcal{L}_{\mathrm{POI}}^{\mathrm{final}},$$

where

$$\mathcal{L}_{\mathrm{POI}}^{\mathrm{final}}=\frac{1}{n_{P}}\sum_{i=1}^{n_{P}} \left\| \hat{x}_{i}^{P,final}-x_{i}^{P,ref} \right\|^{2}.$$

Here, $n_{P}$ denotes the number of POI residues, while $\hat{x}_{i}^{P,final}$ and $x_{i}^{P,ref}$ denote the refined and experimental coordinates of residue $i$, respectively. Although the initial POI coordinate loss is retained in the objective, only the refined POI coordinate loss provides gradients to the refinement module under the frozen-backbone setting.

Both stages employ the AdamW optimiser with an initial learning rate of ${10}^{-4}$, a weight decay of ${10}^{-4}$, a batch size of 16 and gradient-norm clipping at 9. Backbone training comprises 1,000 epochs, with the learning rate reduced by a factor of 10 at epoch 800. The refinement module is configured for 100 training epochs, with the learning rate reduced by a factor of 10 at epoch 80. Feature and coordinate noise are disabled during refinement training.

**5. Inference and ligand geometry post-processing**

During inference, 40 candidate ternary structures are generated for each PROTAC using independent random seeds to sample different initial ligand conformations and molecular placements. Predicted ligand coordinates are subjected to geometry-constrained post-processing to restore local covalent geometry.

The POI poses are ranked by their mean pairwise RMSD in the fixed E3 reference frame, as defined in Section 2.5. All candidate structures remain in the common reference frame; no further pairwise alignment is performed.

**6. Performance evaluation and comparative protocols**

Protein-protein interface accuracy is evaluated using DockQ (Basu and Wallner 2016) , which combines the fraction of native contacts, ligand RMSD and interface RMSD. An acceptable prediction is defined using the DockQ ≥ 0.23 threshold. Best-of-N DockQ is the maximum DockQ among the N sampled candidates for each complex; Top-1 DockQ is the DockQ of the selected candidate. The rank of the first acceptable prediction is determined by the candidate ordering. CAPRI quality (Méndez *et al.* 2003) classifications and the proportion of predictions with RMSD < 10 Å provide additional evaluation metrics.

**7. Structural descriptors and geometric viability**

For each sampled candidate, heavy-atom coordinates and element-specific van der Waals radii are extracted from the fixed E3 ligase and predicted POI and PROTAC PDB files, excluding hydrogens and water. Solvent-accessible surface area (SASA) is estimated using the Shrake-Rupley algorithm with a solvent probe radius of 1.4 Å and deterministic Fibonacci-sphere sampling. The analysis script defaults to 96 points per atom and an interface cutoff of 10 Å; only atoms within this cutoff of another component are included in the reported SASA difference, while all atoms are considered for occlusion.

Total BSA is defined as the sum of SASA values for the isolated E3 ligase, POI and PROTAC minus the SASA of the ternary assembly. Protein-protein BSA is calculated analogously after removing the PROTAC. These definitions report total surface burial without division by two. Interprotein clashes are counted for heavy-atom pairs whose separation is smaller than the sum of their van der Waals radii minus 0.4 Å. Clash density is the number of such pairs per 100 interface atoms, with interface atoms defined by a 5 Å distance cutoff to the other protein.

The viable pose fraction for a compound is the number of sampled poses passing the geometric viability criteria divided by the number of sampled poses evaluated. This fraction describes the predicted ensemble and is not a thermodynamic population or an estimate of degradation activity.

**8. A statistical summary of the training and test datasets**

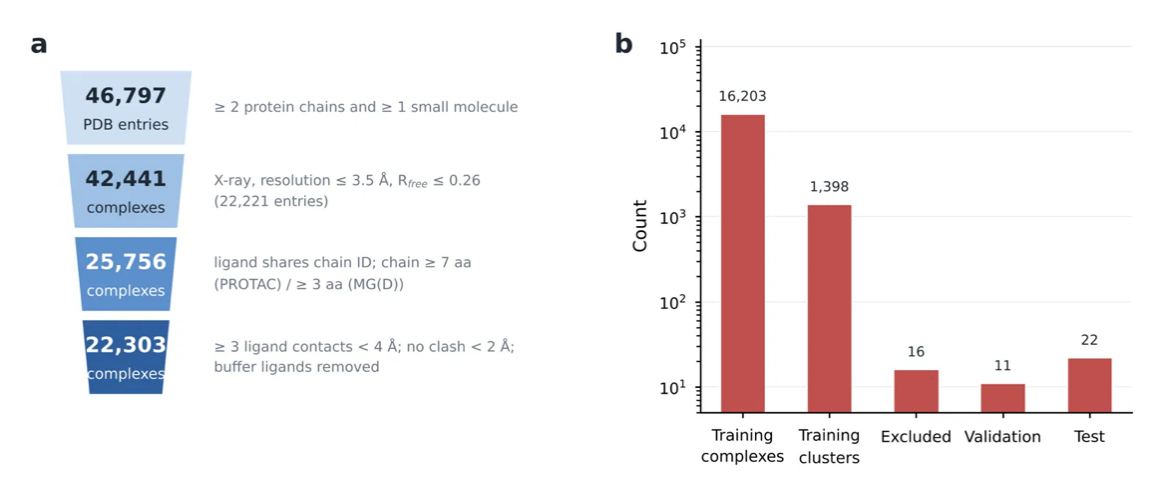
**Supplementary Figure 1**. **a** Filtering pipeline from the initial PDB search to the final set of 22,303 complexes, with the criterion applied at each step. The first two stages are counted in PDB entries and complexes respectively, as a single entry may contribute multiple complexes. **b** Composition of the PROTAC split (logarithmic scale). "Excluded" denotes complexes removed from the training set because they fall in a test cluster.

**9. Similarity-based splitting of the PROTAC set**

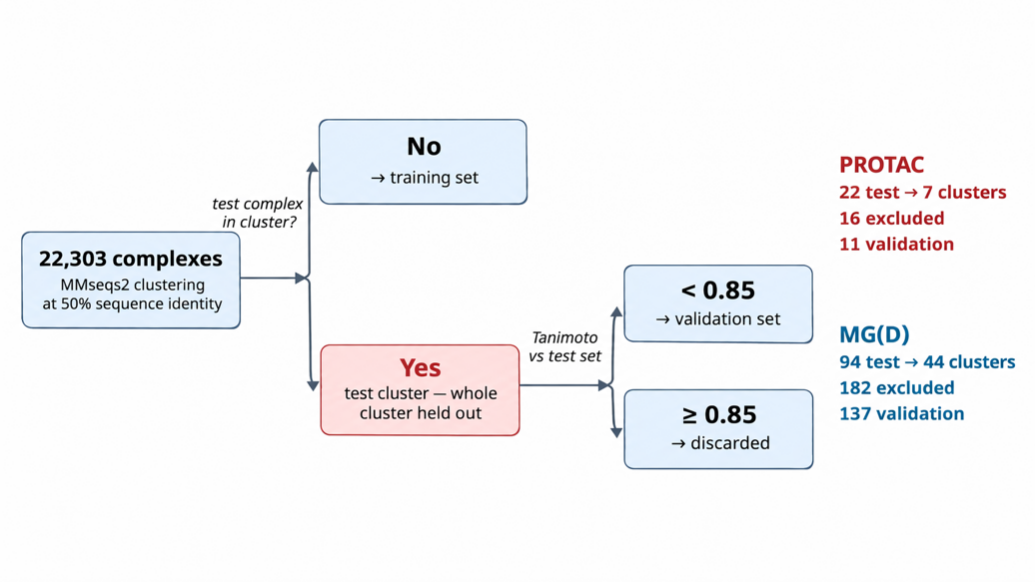

**Supplementary Figure 2**. Complexes were clustered by MMseqs2 at 50% sequence identity. Any cluster containing one of the 22 test complexes was held out in full; among the held-out complexes, those whose ligand was dissimilar to all test ligands (Tanimoto < 0.85) formed the validation set, and the remainder were discarded.

**10. A brief introduction to the compared algorithms**

**PRosettaC:** PRosettaC (Zaidman *et al.* 2020) is a docking-based method developed for predicting PROTAC-mediated ternary complex structures. It initially samples the distances between the two PROTAC anchor points to establish geometric constraints for global protein–protein docking using PatchDock. The resulting docking poses are subsequently refined using RosettaDock, followed by constrained PROTAC conformer generation and energy-based scoring. The predicted ternary complexes are clustered and ranked to identify representative binding configurations.

**Method 4:** Method 4 (Drummond and Williams 2019) is a computational approach implemented in the Molecular Operating Environment (MOE) for modelling PROTAC-mediated ternary complexes. It independently generates protein–protein docking poses and a conformational ensemble of the PROTAC molecule. Compatible protein arrangements and PROTAC conformations are subsequently combined, followed by structural optimisation, scoring and filtering to identify plausible ternary complex structures.

**Method 4B:** Method 4B (Drummond *et al.* 2020) is an extension of Method 4 that incorporates additional geometric constraints during PROTAC conformational sampling. Unlike Method 4, Method 4B constrains the conformations of the two protein-binding moieties to their experimentally determined or modelled bound conformations, thereby reducing the conformational search space. The resulting ternary structures are further optimised, filtered and clustered to improve the identification of native-like configurations.

**FRODOCK-based method:** The FRODOCK-based method (Weng *et al.* 2021) is a component of the PROTAC-Model framework that employs protein–protein docking to generate candidate arrangements of the E3 ligase and target protein. PROTAC conformations compatible with the respective binding geometries are subsequently generated using RDKit. The assembled ternary structures are evaluated through conformational energy calculations, steric compatibility assessment and molecular interaction scoring, followed by clustering and ranking.

**RosettaDock-based method:** The RosettaDock-based method (Weng *et al.* 2021) extends the FRODOCK-based protocol by incorporating an additional local docking refinement step. Representative structures obtained from the initial docking and filtering procedures are refined using RosettaDock to optimise their relative protein orientations and intermolecular interactions. This additional refinement aims to improve the structural accuracy of the predicted ternary complexes.

**BOTCP:** Bayesian Optimisation for Ternary Complex Prediction (BOTCP) (Rao *et al.* 2023) is a machine learning-based approach that employs Bayesian optimisation to efficiently explore the conformational space of PROTAC-induced ternary complexes. It integrates protein–protein interaction scores with PROTAC conformational energies to guide candidate sampling. Additional scoring functions based on PROTAC stability and protein interaction restraints are employed to filter and re-rank candidate structures.

**AlphaFold 3:** AlphaFold 3 (Abramson *et al.* 2024) is a deep learning framework developed for predicting the structures of biomolecular complexes involving proteins, nucleic acids, small molecules and other molecular components. It employs a Pairformer architecture to learn molecular representations and a diffusion-based module to generate three-dimensional atomic coordinates. AlphaFold 3 can directly predict the structures of protein–PROTAC–protein complexes within a unified biomolecular structure prediction framework.

**Chai-1:** Chai-1 (team *et al.* 2024) is a multimodal foundation model designed for predicting biomolecular structures and interactions. It integrates molecular representations within a unified structure prediction framework supporting proteins, nucleic acids and small molecules. Chai-1 can additionally incorporate experimentally derived structural restraints to guide complex prediction, enabling its application to diverse protein–ligand systems, including PROTAC-induced ternary complexes.

**DeepTernary:** DeepTernary (Xue *et al.* 2025) is an end-to-end geometric deep learning framework specifically developed for predicting ternary complex structures induced by PROTACs and molecular glue degraders. It employs an SE(3)-equivariant graph neural network incorporating intra-graph message passing and ternary inter-graph attention to jointly encode the three molecular components. A query-based pocket-point decoder extracts spatial information from the learned representations to reconstruct ternary complex structures and estimate prediction confidence. DeepTernary was trained on a curated dataset of ternary complexes (TernaryDB) and evaluated on PROTAC-induced ternary complexes using a zero-shot prediction protocol.

**11. Performance comparison of TRIAD on PROTAC-induced ternary complex structure prediction.**

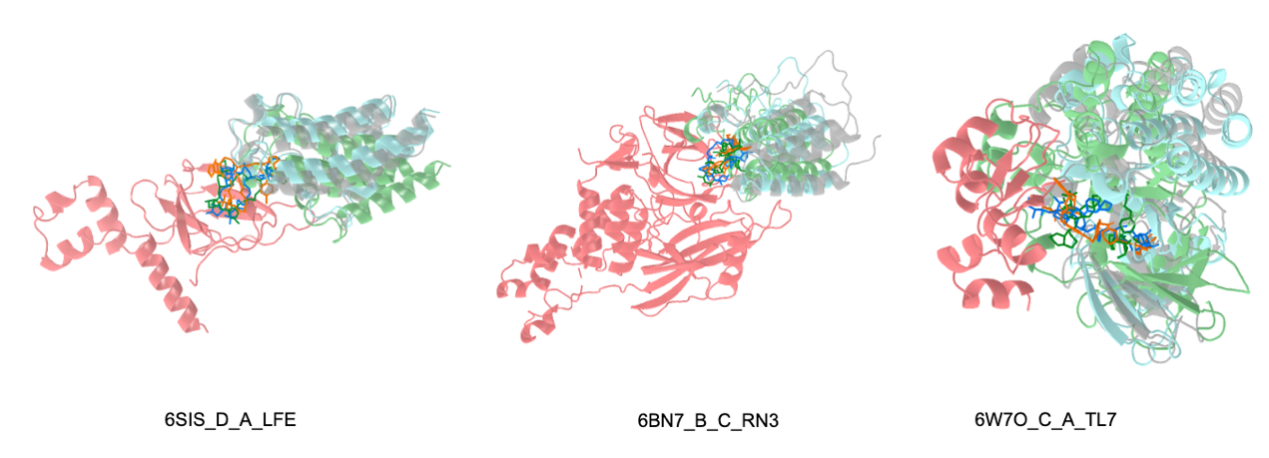

**Supplementary Figure 3**. Structural superimposition of TRIAD’s top-ranked predictions (cyan and blue for the protein and ligand, respectively) , DeepTernary's top-ranked predictions (green for the protein and ligand, respectively) , and experimentally determined structures (gray and orange for the protein and ligand, respectively) for three representative complexes.

**12. Calibration of the steric viability filter and its relationship to degradation potency**

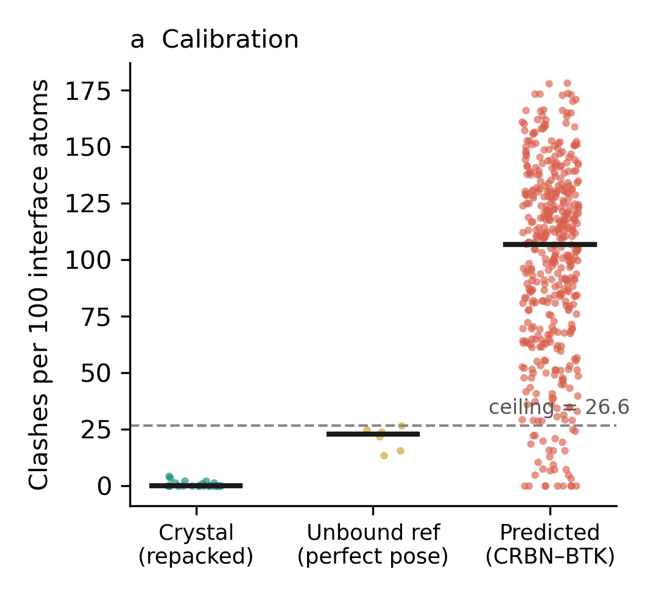

**Supplementary Figure 4**. Clashes per 100 interface atoms for three sets of structures: repacked crystal structures, which define the lower bound (median ≈ 0); unbound components placed in the correct pose, representing the clash level unavoidable without side-chain relaxation (median ≈ 22); and predicted CRBN-BTK poses (median ≈ 107, range 0–180). Each point is one structure and horizontal bars mark medians. The dashed line indicates the ceiling of 26.6 clashes per 100 interface atoms used to define a sterically viable pose.

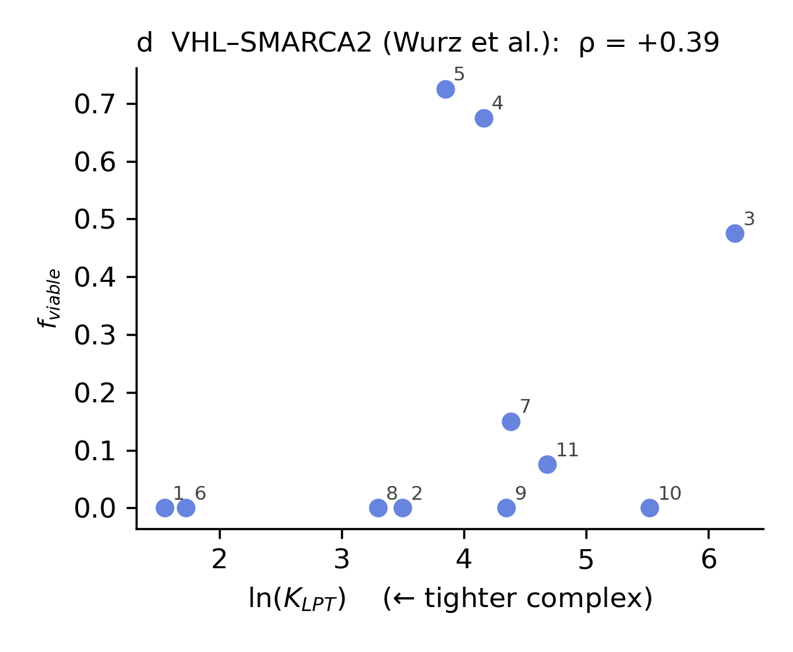

**Supplementary Figure 5**. Fraction of viable poses against ln(Kₗₚₜ) for the 11 PROTACs of Wurz et al., labelled by PROTAC ID; Spearman ρ = +0.39. Lower ln(Kₗₚₜ) corresponds to a tighter ternary complex.

**13. Performance comparison of TRIAD on cancer-relevant SMARCA2 ternary complexes**
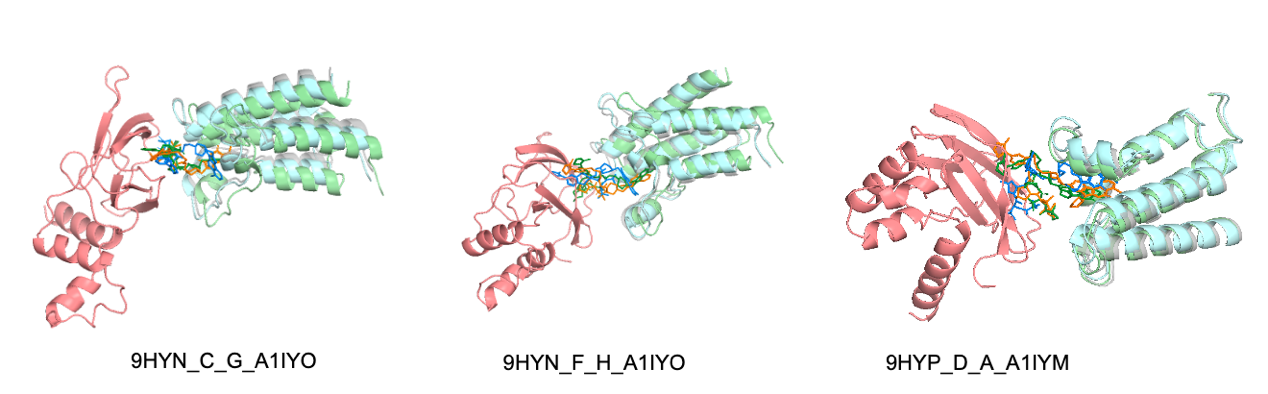

**Supplementary Figure 6**. Structural superimposition of TRIAD's top-ranked predictions (cyan and blue for the protein and ligand, respectively) , DeepTernary's top-ranked predictions (green for the protein and ligand, respectively) , and experimentally determined structures (gray and orange for the protein and ligand, respectively) for VHL-PROTAC-SMARCA2 complexes.
